# Target-aligned retrieval for unseen single-gene perturbation prediction

**DOI:** 10.64898/2026.12.14.773845

**Authors:** Sairam Babu, P K Vinod

**Affiliations:** Centre for Computational Natural Sciences and Bioinformatics IIIT Hyderabad, Gachibowli, Hyderabad 500032

## Abstract

A central problem in virtual cell modelling is predicting how gene expression changes in response to a previously unseen perturbation. We ask whether measured responses to single-gene perturbations can be combined to predict the response to a new target in the same cellular context. We present Target-Aligned Retrieval (TAR), which uses multiple sources of gene similarity to weight and combine observed perturbation responses. Before retrieval, TAR replaces each perturbation’s direct target effect with the mean change in that gene across other perturbations, retaining the original effect for a separate estimate of the query gene’s response. With seven similarity sources, TAR fits ten parameters. On each dataset, TAR achieved a higher mean Pearson delta correlation for differentially expressed genes than the uniform mean baseline and was always better than or comparable to every other evaluated method, including GEARS, TxPert, scLAMBDA, State, PT-RAG and OTGenePert. In RPE1, the mean Pearson correlation between predicted and observed changes across the top 20 differentially expressed genes was 0.7910 for TAR, compared with 0.6316 for the uniform mean.

## 1 Introduction

Virtual cell modelling refers to a set of problems in which single-cell RNA sequencing measurements are available for cells under different conditions, and the goal is to predict expression for a cell type and condition pair that has not been measured. Here we study one version of that problem: given control cells and the responses to a set of single-gene perturbations, we predict the response to a previously unseen perturbation in the same dataset. The target gene is unseen as a *perturbation*, although its expression in the control cells and its embedding representations are available.

Let *G* be the set of measured genes and let 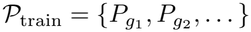 be the training perturbations, where 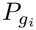 is the population of cells in which the *i*^th^ gene is perturbed. For each 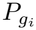 *∈ P*_train_ we observe the perturbed cells. For a perturbation 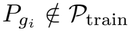, the goal is to generate a population 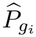 that matches 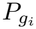 in distribution, and whose pseudobulk 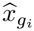 matches the true pseudobulk 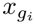, including its change relative to the control pseudobulk. This is an unseen-class generation problem: the class is the perturbed gene, and each observed perturbed expression carries information about how the expression under unseen perturbations may look.

We present Target-Aligned Retrieval (TAR). For an unseen query perturbation, it:

- Scores training perturbations using several gene-similarity sources.
- Combines their measured response vectors to predict the change in the query’s pseudobulk expression.
- Generates cells from that predicted mean and control-cell deviations.

In datasets with all seven similarity sources, this gives a retrieval model with ten fitted parameters (Figure 1). We ask whether retrieval of measured perturbation deltas can serve as the main prediction mechanism for unseen single-gene perturbations. Across Adamson, Replogle K562, Replogle RPE1 and Norman, TAR achieves the highest mean DE ΔPCC of all compared models (0.921, 0.759, 0.791 and 0.600, respectively) while fitting at most ten parameters. Because each prediction is a weighted combination of measured training deltas, the retrieval weights also show which training perturbations inform each prediction.

**Figure 1:**
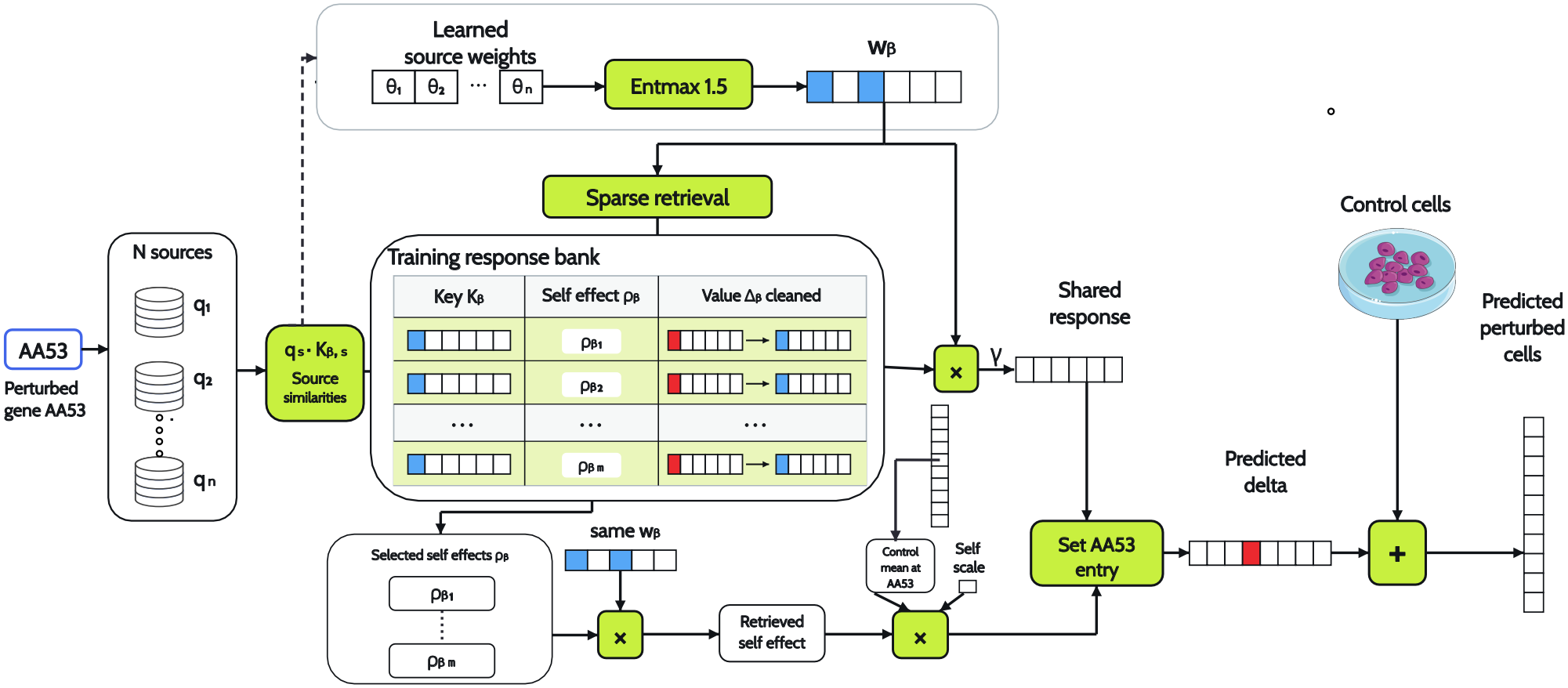
TAR retrieval schematic. Gene representations and measured perturbation responses supply information about an unseen target gene. The query is compared with bank perturbations using multiple similarity sources; the selected response vectors are combined to predict a change from the control mean. The schematic allows an arbitrary number of sources. With seven sources, TAR fits ten parameters in total: seven source logits, a temperature, a response scale and a target scale. Target alignment and the separate query-target correction are defined in Methods. Artwork: Servier Medical Art (CC BY 4.0); Health Icons and Bioicons (CC0); NIH BioArt Source (public domain); OpenMoji (CC BY-SA 4.0).

## 2 Related Work

Early work on perturbation transfer asked whether a response measured in one group of cells could be used in another. scGen learns a mean latent shift between control and perturbed cells of a particular cell line and then predicts the gene expression of the same perturbed genes in different cellular contexts [1].

One way to predict an unseen perturbation is to learn how a gene representation maps to an expression response. GEARS uses a graph of gene relationships to share information across genes [2]. scLAMBDA uses gene embeddings in a generative model that separates variation due to biological heterogeneity from variation due to perturbation [3]. The two methods use different models of the resulting cells, but both depend on information about the query gene beyond its observed perturbation response, since that response is unavailable at test time.

Other models put more emphasis on context or on the distribution of treated cells. TxPert combines biological knowledge graphs to predict perturbation effects across several out-of-distribution settings [4]. State predicts responses across sets of cells and was developed for transfer across cellular contexts [5]. OTGenePert uses prior gene representations and an optimal-transport objective to align predicted and observed treated-cell populations without paired control and treated cells [6]. CellOT uses neural optimal transport to predict single-cell responses to treatments across settings [7].

Simple statistical baselines are strong competitors on this task. Ahlmann-Eltze and colleagues compared deep models with a training-mean predictor and a linear model on unseen single-gene perturbations, and found that these simple baselines were difficult to beat [8]. Wong and colleagues showed that predicting the mean perturbed expression for all cells, while suppressing the expression of the perturbed gene, can outperform several learned models under their evaluation [9]. These results, together with the observation that responses to different genetic perturbations are often similar, motivate a model that reconstructs perturbed transcriptomes from other measured perturbed transcriptomes.

Retrieval offers another way to use the training perturbations themselves. PT-RAG uses differentiable retrieval in an embedding space to retrieve a representation for the query perturbation, which a State-Transition (ST) decoder then uses to generate the perturbed cell population [10]. TAR instead makes the retrieved measured mean responses themselves the basis of the prediction. A small fitted rule decides which measured responses to combine, while target alignment handles the direct effect on each perturbation’s own gene separately.

## 3 Methods

### 3.1 Constructing the response bank

Within each training fold, expression values are log-normalised before any of the computations below. We keep genes detected in at least three cells and cells with at least 200 detected genes. Let the remaining training control cells and the treated cells of each bank condition *b* be

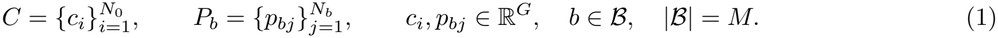

For each training condition we compute one pseudobulk mean and express it as a delta from the training-control mean:

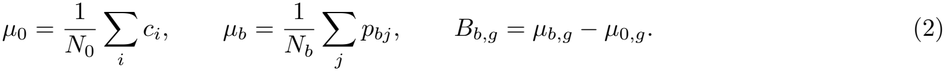

The rows of *B ∈* ℝ^*M ×G*^ are the perturbation deltas of the training bank. Because expression is log-normalised, each entry *B*_*b,g*_ is a difference of log expression. Training and test perturbation conditions are disjoint within each fold, and only training conditions enter the bank.

### 3.2 Target alignment of bank responses

In knockdown and knockout screens, each bank row carries a large direct effect at its own target gene. This direct target effect can be much larger than the remaining (trans) response. If it were transferred to a query, it would place a spurious large change at a coordinate of the prediction that is unrelated to the query target. When the bank target is measured, its coordinate and direct effect are

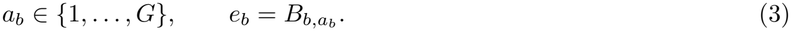

The target-aligned bank replaces that single entry by the mean perturbation delta of the other bank perturbations at the same gene, while leaving all other entries of the row intact:

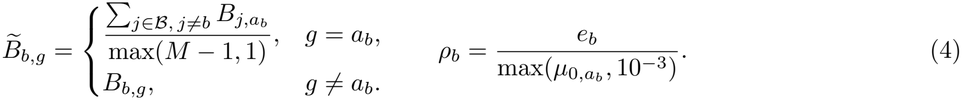

Because *B* and *µ*_0_ are on the log-normalised scale, *ρ*_*b*_ is the change in log expression of the target gene relative to its control log expression; it is not a fold change. It serves as a scale-free measure of self-knockdown strength that can be transferred between targets with different baseline expression, since at inference it is multiplied by the control mean of the query target. The original direct effect is therefore kept separately, as *ρ*_*b*_, for the self-knockdown estimate at inference. Similarities derived from responses instead use the matrix *R*, in which the measured target entry of each row is set to zero:

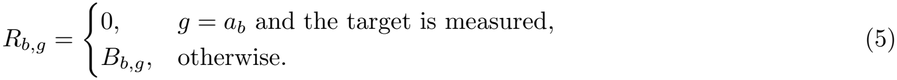

### 3.3 Combining deltas through retrieval

The model accepts any number of similarity sources. Each source supplies a score between a query gene and every bank perturbation. Sources may use prior gene representations, control-cell coexpression, or response information derived only from the training bank. The full model uses seven sources: HiG2Vec embeddings [11], GenePT embeddings [12], STRING [13], GO [14], control-cell coexpression, response-column correlation, and the effect of a bank perturbation on query-gene expression. Coexpression is computed on a subset *I*_0_ of training controls. For measured query and bank targets, the three data-derived scores are

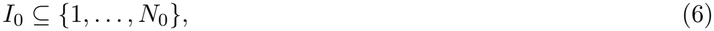

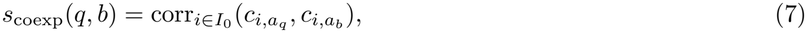

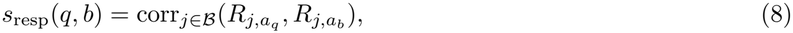

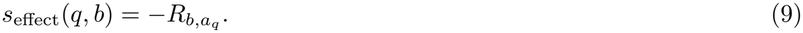

The subset *I*_0_ is a fixed-seed sample of at most 6000 training controls. In training reconstruction, the response-column correlation omits the queried bank row. Target coordinates that are not measured contribute zero-valued columns. For each query, each source is standardized over the bank candidates:

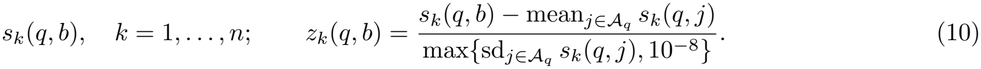

The candidate set *A*_*q*_ includes every bank row at inference; during training reconstruction it excludes the queried row. A softmax over fitted source logits gives nonnegative source weights that sum to one. A positive temperature controls how concentrated the reference weights become, and the reference weights are computed with sparse entmax aggregation:

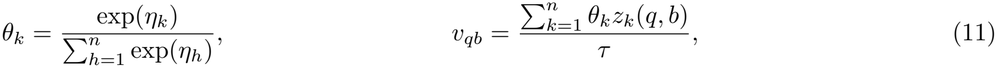

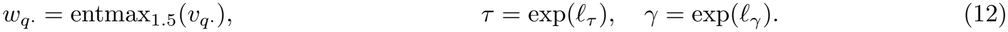

Unlike softmax, entmax_1.5_ can assign exactly zero weight to weakly similar references, so each prediction is formed from a sparse set of measured responses. The retrieved change is the retrieval-weighted mean of aligned deltas, scaled by the global amplitude *γ*. The query-target entry is estimated separately from the retrieved relative self-knockdown effects, scaled by the target scale *β*, and overwritten at inference. The parameter count for the basic model is

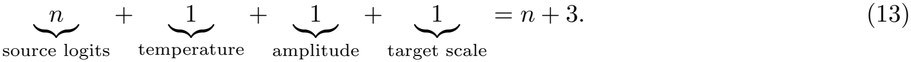

One source-logit degree of freedom is redundant under softmax. The parameter count grows with the number of sources, but the retrieval rule is unchanged. With seven sources the model has ten parameters; on K562, where one source is unavailable, it has nine.

### 3.4 Training phase

Each training perturbation is used as a query in turn. Its perturbation delta is masked from the retrieval candidates, and response-column similarities omit that row when they are calculated for the query. The model reconstructs the original, unaligned training response from the other references. This leave-one-out reconstruction mirrors the test-time task, in which the queried perturbation is absent from the bank. Fitting therefore uses only the training conditions of a fold, and the conditions held out in that fold are used only for evaluation. For a training condition *b, D*_*b*_ denotes the top-20 differentially expressed genes for that condition, and the losses on a gene set *H* are

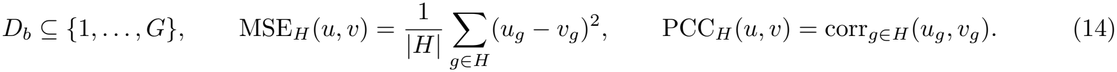

For an eligible training query, the objective combines the error over all measured genes, the error over its top-20 differentially expressed genes, and two response-correlation losses:

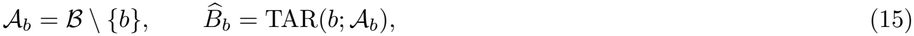

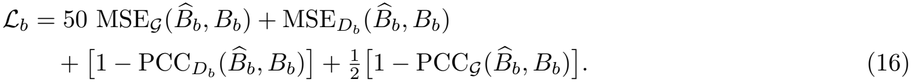

The loss is averaged over bank rows with valid evaluation labels. Source logits, log temperature, log amplitude and the target scale are fitted jointly with Adam for 300 steps at a learning rate of 0.05. The temperature is clipped to the interval [0.01, 5] after each update.

### 3.5 Inference phase

For an unseen query, source scores are computed against every training-bank row, standardized over that bank and combined with the fitted parameters to obtain the retrieval weights *w*_*qb*_. The prediction is first formed from the aligned bank as the retrieval-weighted mean of the aligned perturbation deltas 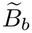, scaled by the amplitude *γ*. The query-target entry is then replaced by the target term, which is the self-knockdown estimate: the query’s control mean 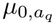, scaled by *β* and multiplied by the retrieval-weighted mean of the relative target effects *ρ*_*b*_ of the bank rows:

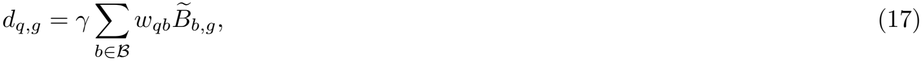

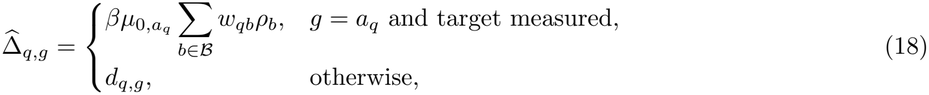

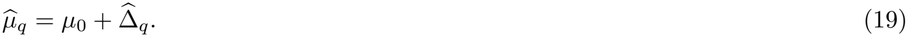

The fitted target scale *β* therefore affects only the target term. If the query target is not measured, no target term is written and every coordinate is taken from *d*_*q*_. The primary output is the predicted mean response 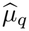. When the evaluation requires predicted cells, an optional cell generator adds scaled control-cell deviations around that mean:

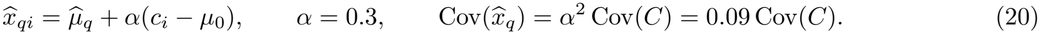

The generator places the cell-to-cell variation of the control population, shrunk by *α*, around the predicted mean, so that the modelling in TAR is concentrated on the mean response.

### 3.6 Evaluation setup

We analyse the Adamson CRISPR interference (CRISPRi) Perturb-seq screen [15] (GEO GSE90546), the Replogle K562 and RPE1 essential-gene CRISPRi screens [16] (Figshare data), and the single-gene subset of the Norman CRISPR activation screen [17] (GEO GSE133344). We use five held-out folds per dataset, with a separate five-fold split for Norman.

The external comparators are GEARS [2], TxPert [4], scLAMBDA [3], State [5], PT-RAG [10] and OTGenePert [6]. We also include an entmax composed-delta model with retrieval pretraining. Methods share fold assignments within each benchmark. Coverage varies by method and dataset. For example, GEARS filters conditions by GO-graph coverage, and PT-RAG filters by GenePT coverage in Adamson and Replogle. GEARS has four scored folds in Adamson, and PT-RAG has three in Norman. We report means and population standard deviations over the available folds.

We use standard metrics for perturbation expression prediction. Because the models generate a population of cells for each perturbation, we compare the generated and true cell populations with the Wasserstein-2 and Sinkhorn distances. We also evaluate the pseudobulk of each generated population: the Pearson correlation and mean squared error (MSE) between the true and predicted perturbed pseudobulk, and ΔPCC, the Pearson correlation computed on the change from the control pseudobulk. Each of these metrics also has a DE version, computed only on the differentially expressed genes of each condition. DE ΔPCC is the primary response metric.

For each perturbation, we measure DEG recovery by comparing the predicted top 20 genes with the observed top 20 non-dropout DE genes. The mean-based scorer ranks genes by the absolute predicted change from the observed control mean. Entmax with retrieval pretraining uses a Welch-test ranking. For Norman, the older State and PT-RAG evaluator prioritises the ctrl+X DE key and ranks DEG predictions relative to predicted controls. The shared mean-based evaluator prioritises the X+ctrl key when both orientations are present.

In the supplementary comparisons, the RPE1 TAR DE ΔPCC of 0.791 comes from the native evaluation in Table 2. The other supplementary TAR metrics for Adamson and Replogle use the TxPert evaluation convention.

**Table 1:**
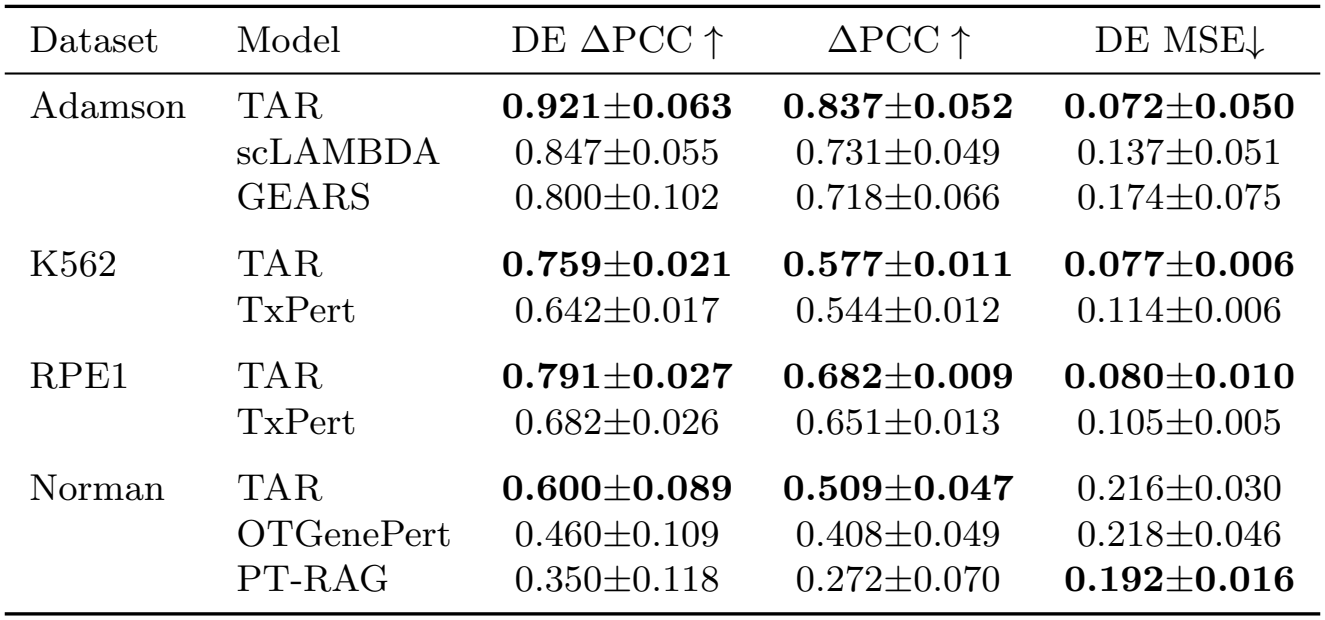
Held-out mean-response metrics for TAR and selected comparators. Values are fold mean *±* population SD over the available folds. DE ΔPCC is the primary response metric. The best displayed value for each dataset and metric is in bold. The RPE1 row for TAR uses native test conditions.

| Dataset | Model | DE ΔPCC ↑ | ΔPCC ↑ | DE MSE↓ |
|---|---|---|---|---|
| Adamson | TAR | **0.921±0.063** | **0.837±0.052** | **0.072±0.050** |
|  | scLAMBDA | 0.847±0.055 | 0.731±0.049 | 0.137±0.051 |
|  | GEARS | 0.800±0.102 | 0.718±0.066 | 0.174±0.075 |
| K562 | TAR | **0.759±0.021** | **0.577±0.011** | **0.077±0.006** |
|  | TxPert | 0.642±0.017 | 0.544±0.012 | 0.114±0.006 |
| RPE1 | TAR | **0.791±0.027** | **0.682±0.009** | **0.080±0.010** |
|  | TxPert | 0.682±0.026 | 0.651±0.013 | 0.105±0.005 |
| Norman | TAR | **0.600±0.089** | **0.509±0.047** | 0.216±0.030 |
|  | OTGenePert | 0.460±0.109 | 0.408±0.049 | 0.218±0.046 |
|  | PT-RAG | 0.350±0.118 | 0.272±0.070 | **0.192±0.016** |

**Table 2:** RPE1 component ablation on native test sets across five folds. Values are fold means *±* population SD. “Aligned” replaces each reference’s own target entry before response retrieval; “target term” denotes the separately retrieved effect written at the query target. All variants use the same source set and fitting schedule.

| Variant | DE ΔPCC ↑ | ΔPCC ↑ | DE MSE↓ |
|---|---|---|---|
| Raw bank, no target term | 0.6933 ± 0.0475 | 0.6737 ± 0.0093 | 0.0989 ± 0.0094 |
| Aligned bank, no target term | 0.6933 ± 0.0475 | 0.6739 ± 0.0094 | 0.0985 ± 0.0097 |
| Raw bank, target term | 0.78412 ± 0.02789 | 0.68021 ± 0.00915 | 0.08123 ± 0.00952 |
| Aligned bank, target term | 0.7910 ± 0.0266 | 0.6815 ± 0.0088 | 0.0796 ± 0.0095 |

Distribution distances depend strongly on each model’s cell-generation procedure and training loss. We therefore report them, together with the other detailed metrics, in the accompanying comparison tables, and rank models primarily by the pseudobulk response metrics.

To measure the contribution of each part of the model, we run three ablations:

i. *Component ablation:* we remove the self-knockdown target term and, separately, the target-alignment step.
ii. *Similarity-source ablation:* we fit the model with each similarity source left out in turn, and with each source alone.
iii. *Response-bank ablation:* we replace the measured perturbation deltas in the training bank with random vectors.

As an embedding control, we replace the gene embeddings with Gaussian gene vectors. As a mean baseline, we report the uniform bank mean, the unweighted mean of the training-bank perturbation deltas.

## 4 Results

### 4.1 Prediction of held-out perturbations

Table 1 reports mean-response metrics for TAR and selected competing models on each dataset. Supplementary Figure S1 shows the all-gene ΔPCC benchmark scores. TAR has the highest reported mean DE ΔPCC on all four datasets (0.921 on Adamson, 0.759 on K562, 0.791 on RPE1 and 0.600 on Norman). The margins over the strongest reported competitor are 0.074 on Adamson (scLAMBDA), 0.117 on K562 (TxPert), 0.109 on RPE1 (TxPert) and 0.140 on Norman (OTGenePert, 0.460). TAR also has the highest all-gene ΔPCC on all four datasets. Its DE MSE is lowest on Adamson, K562 and RPE1 (0.072, 0.077 and 0.080). On Norman, PT-RAG has the lowest DE MSE (0.192), compared with 0.216 for TAR. Because each prediction is a weighted average of measured responses from the training bank, it recovers the direction of the response more reliably than its magnitude, since averaging shrinks the largest effects; this favours correlation-based metrics such as DE ΔPCC over the magnitude-based DE MSE. These results show that retrieval of measured responses is sufficient to serve as the main prediction mechanism for unseen single-gene perturbations within a known cellular context.

The fold-level view gives a second check on these averages (Supplementary Figure S2). TAR has the highest DE ΔPCC in each K562 and RPE1 fold. The heatmaps also show the mean-of-bank reference and the greater variation of some competing models across folds.

The fitted self-target scale of TAR is about 0.05 on Norman, compared with 0.76–0.93 on the CRISPRi datasets (Supplementary Figure S3). The small scale suppresses the contribution of the target term on this CRISPR activation screen. Because the target scale is fitted per fold rather than fixed, the model learns from the data whether the self-knockdown term is informative for a given screen.

### 4.2 Training-bank dependence

Because TAR reconstructs each prediction from the training bank, its performance may depend on which perturbations the train-test split places in that bank. We quantified this dependence in three ways, each relative to the other models: (i) the variation in performance across training splits; (ii) the performance on the worst split, compared with the other models on that split; and (iii) the variation in performance across test genes within a split, depending on the composition of the training bank. In all three respects, the variation of TAR is comparable to that of the baselined models (Supplementary Material). Although TAR has no learned gene-level parameters and relies on the training bank, it is not more sensitive to the train-test split than the parametric models. This is consistent with the fitted rule weighting several similarity sources rather than depending on a few specific references.

### 4.3 Fitted similarity and transfer parameters

Supplementary Figure S3 shows the fitted source weights across folds. The largest mean weights are GO in Adamson (0.343), GenePT in K562 (0.419), STRING in RPE1 (0.547), and response-profile similarity in Norman (0.278). The fitted weights indicate which kind of gene relationship best predicts shared responses in each cell line or screen, and they can serve as a heuristic for interpreting the co-retrieval patterns of the model. Because the favoured similarity source differs between datasets, a single fixed similarity measure is unlikely to suit every screen; fitting a small number of source weights allows TAR to adapt its notion of gene similarity to each screen. In Norman, a CRISPRa screen, the preference for response-profile similarity is consistent with prior knowledge of loss-of-function relationships transferring less directly to activation.

### 4.4 Ablation study

#### 4.4.1 Component ablation

Table 2 separates bank alignment from the self-knockdown target term on the native RPE1 test sets; the aligned bank with the target term is the full model reported in Table 1. Without the target term, target alignment leaves DE ΔPCC unchanged: it is 0.6933 with either the raw bank or the aligned bank. Adding the target term to the aligned bank raises DE ΔPCC from 0.6933 to 0.7910 and lowers DE MSE from 0.0985 to 0.0796, while all-gene ΔPCC changes less, from 0.6739 to 0.6815. The target term acts on a single coordinate, yet it accounts for most of the DE gain, because the perturbed gene is typically among the most strongly differentially expressed genes and the DE-restricted metric is therefore highly sensitive to its value. The small change in all-gene ΔPCC is consistent with this explanation. The raw bank with the target term (Table 2) isolates the contribution of alignment when the target term is active.

#### 4.4.2 Embedding ablation and reference selection

The fixed Gaussian embeddings remove the gene relationships supplied by the real similarity sources while leaving the measured response bank in place. Without the target term, the random-embedding model scores at the level of the uniform bank mean, which is the mean baseline in this study (the unweighted mean of training-bank deltas, with no fitted parameters and no target term): 0.6277 and 0.6316 DE ΔPCC, respectively (Table 3). The full real-source model reaches 0.6933 under the same no-target-term setting, so real gene representations are what allow reference selection to improve on the mean baseline. Random embeddings give the retrieval no basis for preferring one reference over another, so the retrieval weights stay close to uniform and the prediction reduces to the mean baseline. The gap from 0.6277 to 0.6933 therefore measures the value of gene representations for choosing which measured responses to transfer. With the target term enabled, random embeddings reach 0.7415, while real sources reach 0.7910 and give lower DE MSE (0.0796 versus 0.1109). The target term therefore contributes even when reference ranking is uninformative, and informative reference selection adds a further gain on top of it. On the other native test sets, full TAR, including its target term, also exceeds the uniform bank mean in DE ΔPCC: 0.9212 versus 0.7858 in Adamson, 0.6018 versus 0.4424 in Norman, and 0.8094 versus 0.4345 in K562.

**Table 3:**
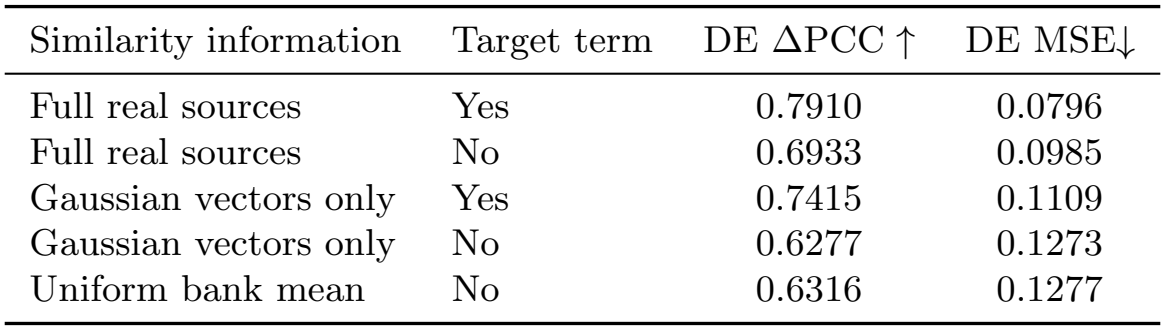
RPE1 embedding and selection controls on native test sets. Entries are means over five folds; Gaussian-vector entries also average five fixed random seeds. All fitted variants use the measured response bank. The uniform bank mean is the mean baseline: it has no fitted parameters or target term.

| Similarity information | Target term | DE ΔPCC ↑ | DE MSE↓ |
|---|---|---|---|
| Full real sources | Yes | 0.7910 | 0.0796 |
| Full real sources | No | 0.6933 | 0.0985 |
| Gaussian vectors only | Yes | 0.7415 | 0.1109 |
| Gaussian vectors only | No | 0.6277 | 0.1273 |
| Uniform bank mean | No | 0.6316 | 0.1277 |

#### 4.4.3 Response-bank ablation

The randomized-bank experiment asks whether the response vectors being combined carry useful information. Replacing the measured training deltas with independent standard-normal vectors before fitting reduces DE ΔPCC on every dataset, from 0.8718 to 0.1022 on Adamson and from 0.5178 to −0.1342 on Norman, and raises DE MSE on every dataset (Table 4). Both variants omit the target term, so the comparison isolates the response bank and the similarities derived from it. This control tests whether the predictive signal comes from the measured responses being retrieved, not from the fitted retrieval rule alone. Because the retrieval rule and the similarity sources are unchanged apart from the recomputed response-derived similarities, the collapse indicates that the accuracy of TAR comes from transferring measured responses, not from the fitting procedure.

**Table 4:** Response-bank ablation on native test sets. TAR is fitted after substitution of the training-bank deltas by independent standard-normal vectors; response-derived similarities are recomputed. Both variants omit the target term. Values are five-fold means, additionally averaged over five Gaussian seeds for the randomized bank.

|  | DE ΔPCC ↑ |  | DE MSE↓ |  |
| Dataset | Measured | Random | Measured | Random |
|---|---|---|---|---|
| Adamson | 0.8718 | 0.1022 | 0.0940 | 0.3216 |
| Norman | 0.5178 | −0.1342 | 0.1891 | 0.2812 |
| RPE1 | 0.6933 | 0.1984 | 0.0985 | 0.1996 |
| K562 | 0.6278 | 0.2994 | 0.1280 | 0.2333 |

#### 4.4.4 Similarity-source ablation

Removing STRING gives the largest RPE1 decline among the seven leave-one-source-out fits: test DE ΔPCC falls from 0.7910 to 0.7752, and DE MSE rises from 0.0796 to 0.0882 (Table 5). Removing any of the other six sources changes test DE ΔPCC by less than 0.001. Among the single-source fits, STRING alone reaches 0.7916 and matches the full seven-source model, which assigns STRING its largest mean source weight in RPE1 (0.547; Supplementary Figure S3). The fitted rule therefore recovers the dominant source without manual source selection, and on RPE1 the remaining sources are largely redundant with STRING rather than harmful. On RPE1 the similarity sources appear to carry overlapping information about which perturbations share responses, and the fitted source weights concentrate on the most informative one; because the largest fitted weight falls on a different source in each dataset, fitting over all sources matters across screens even when one source suffices within a screen.

**Table 5:** RPE1 similarity-source ablation on native test sets. Each source is removed from the full seven-source model or used alone in a refitted model. All variants use the aligned measured bank and retrieved target term. Values are five-fold test means. The full model scores 0.7910 DE ΔPCC and 0.0796 DE MSE.

|  | DE ΔPCC ↑ |  | DE MSE↓ |  |
| Source | Without | Alone | Without | Alone |
|---|---|---|---|---|
| HiG2Vec | 0.7913 | 0.7541 | 0.0793 | 0.1058 |
| LLM | 0.7902 | 0.7740 | 0.0806 | 0.0895 |
| STRING | 0.7752 | 0.7916 | 0.0882 | 0.0800 |
| GO | 0.7915 | 0.7571 | 0.0795 | 0.1026 |
| Coexpression | 0.7909 | 0.7381 | 0.0798 | 0.1109 |
| Response similarity | 0.7911 | 0.7431 | 0.0797 | 0.1082 |
| Effect on query | 0.7911 | 0.7387 | 0.0796 | 0.1142 |

### 4.5 Functional relationships among retrieved references

The two Replogle screens have enough held-out genes to test whether retrieved perturbations are related to the query through a curated protein-complex annotation. Among test genes with at least one CORUM complex partner [18] in the training bank, TAR places roughly half of its retrieval weight on partners, about 23–47 times the uniform-bank share. Its top-weighted entry is a partner for 68–73% of those genes (Supplementary Figure S4). In K562, mean DE ΔPCC is 0.85 when the top-weighted entry is a partner and 0.69 otherwise. TAR is not given CORUM annotations, although STRING and GO partly encode complex membership; its recovery of protein-complex partners indicates that the fitted similarity rule selects references by biologically meaningful relationships, and predictions are most accurate when the top-weighted entry is such a functional relative.

### 4.6 Accuracy by reference-bank support

Accuracy increases with the number of complex partners in the training bank. Part of this trend reflects perturbation effect size, so we also report effect-size-adjusted contrasts. Supplementary Figure S5 shows absolute scores by annotation and partner-count group on a common set of conditions; the pathway-only category uses Reactome annotations [19]. For TAR, genes with at least ten partners have DE ΔPCC of 0.825 in K562 and 0.848 in RPE1, compared with 0.632 and 0.699 for annotated genes with no bank partner. After adjustment for both DE-gene and transcriptome-wide effect size, target measurement and fold, the K562 zero-partner contrast remains −0.147 for DE ΔPCC; the RPE1 contrast is +0.011 (Supplementary Figure S6). The adjusted RPE1 DE MSE penalty remains about 51%. Because TAR predicts from measured responses, the presence of functionally related perturbations in the reference bank defines the regime in which it operates, which suggests that retrieval-based prediction may improve as perturbation atlases grow, without retraining a large model.

Reactome groups offer another descriptive view of accuracy (Supplementary Figure S7). The heatmap shows raw mean DE ΔPCC by top-level category, alongside the fraction of genes with a CORUM partner in the bank; these categories overlap, and their means also reflect effect size and condition difficulty.

## 5 Discussion

The results show that retrieval of measured responses can carry the main prediction for unseen single-gene perturbations. With all seven similarity sources, TAR fits ten scalar parameters to score bank references and transfer their mean responses; on K562 it fits nine because one source is unavailable. Target alignment addresses a coordinate mismatch, because a bank perturbation’s own target entry differs from the trans-response that is transferred to the query. The retrieved target term then supplies a separate estimate of the self-knockdown of the query gene. In the RPE1 ablation, most of the gain over the no-target-term model comes from the self-knockdown target term, which raises DE ΔPCC from 0.6933 to 0.7910. Full TAR exceeds the uniform bank mean on every dataset, and randomizing the response bank causes a large loss. On RPE1, STRING alone nearly matches the full model, and the fitted weights also select it. These gains likely come from separating two kinds of information about a perturbation. The direct effect on the target gene transfers between perturbations as a relative self-knockdown strength, whereas the trans-response transfers between functionally related perturbations.

The bank analysis gives a practical limit to the approach. TAR often retrieves annotated functional relatives, and on K562 its adjusted accuracy is lower when no annotated complex partner is in the training bank. Because annotation is incomplete and related responses can exist outside named complexes, a direct bank-removal experiment would be needed to quantify the contribution of specific bank members; differences between Reactome categories largely follow perturbation effect size and condition difficulty (Supplementary Figure S7).

Our main comparisons concern single-gene perturbations within a dataset. Cell generation uses scaled control residuals, so TAR targets the mean response rather than new cell-state heterogeneity. The linear and CRISPR-informed mean baselines of earlier studies [8, 9] were not evaluated on these folds. Because TAR has few parameters and no gene-specific weights, new measured perturbations can be added to the response bank and used for retrieval without retraining. Future work should test how target-aligned retrieval performs when relevant training responses are sparse or absent.

## 6 Conclusion

TAR predicts unseen single-gene mean responses by retrieving measured training responses and transferring them to a new target through target alignment, with at most ten fitted parameters. It has the highest mean DE ΔPCC on all four evaluated datasets, which supports retrieval as a primary modelling strategy for this task. The bank analysis also shows that the availability of related perturbations is part of its operating regime.

## Author Contributions

Conceptualization: SB and PKV; Methodology: SB; Formal analysis and investigation: SB; Writing - original draft preparation: SB; Writing - review and editing: SB and PKV; Funding acquisition: PKV; Supervision: PKV.

## Supplementary material: Target-aligned retrieval

**Figure S1:**
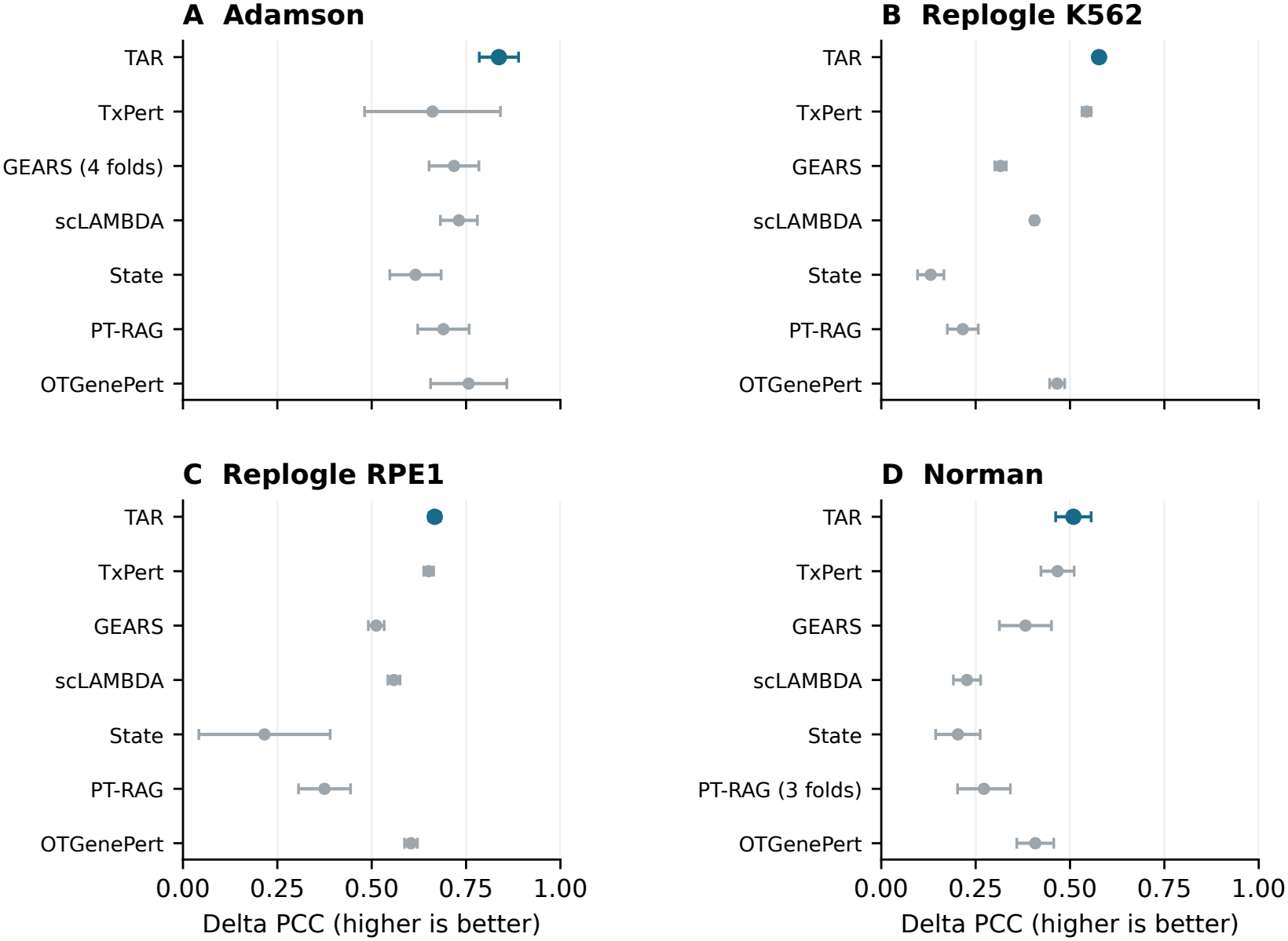
Held-out all-gene ΔPCC across the four datasets, averaged over available folds for each model.

**Figure S2:**
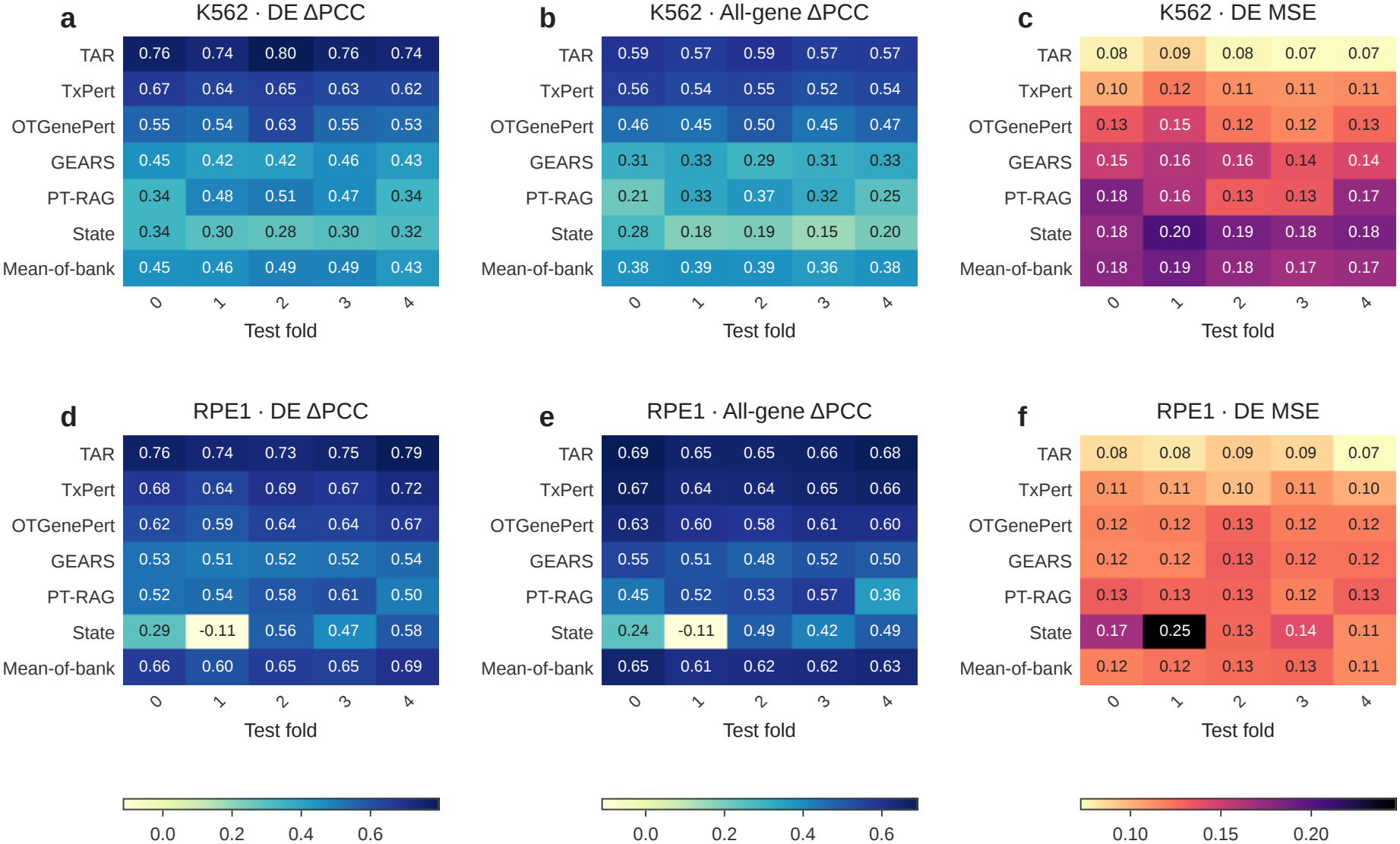
Per-fold DE ΔPCC, all-gene ΔPCC and DE MSE in K562 (a–c) and RPE1 (d–f). The mean-of-bank row shows the uniform training-mean baseline.

**Figure S3:**
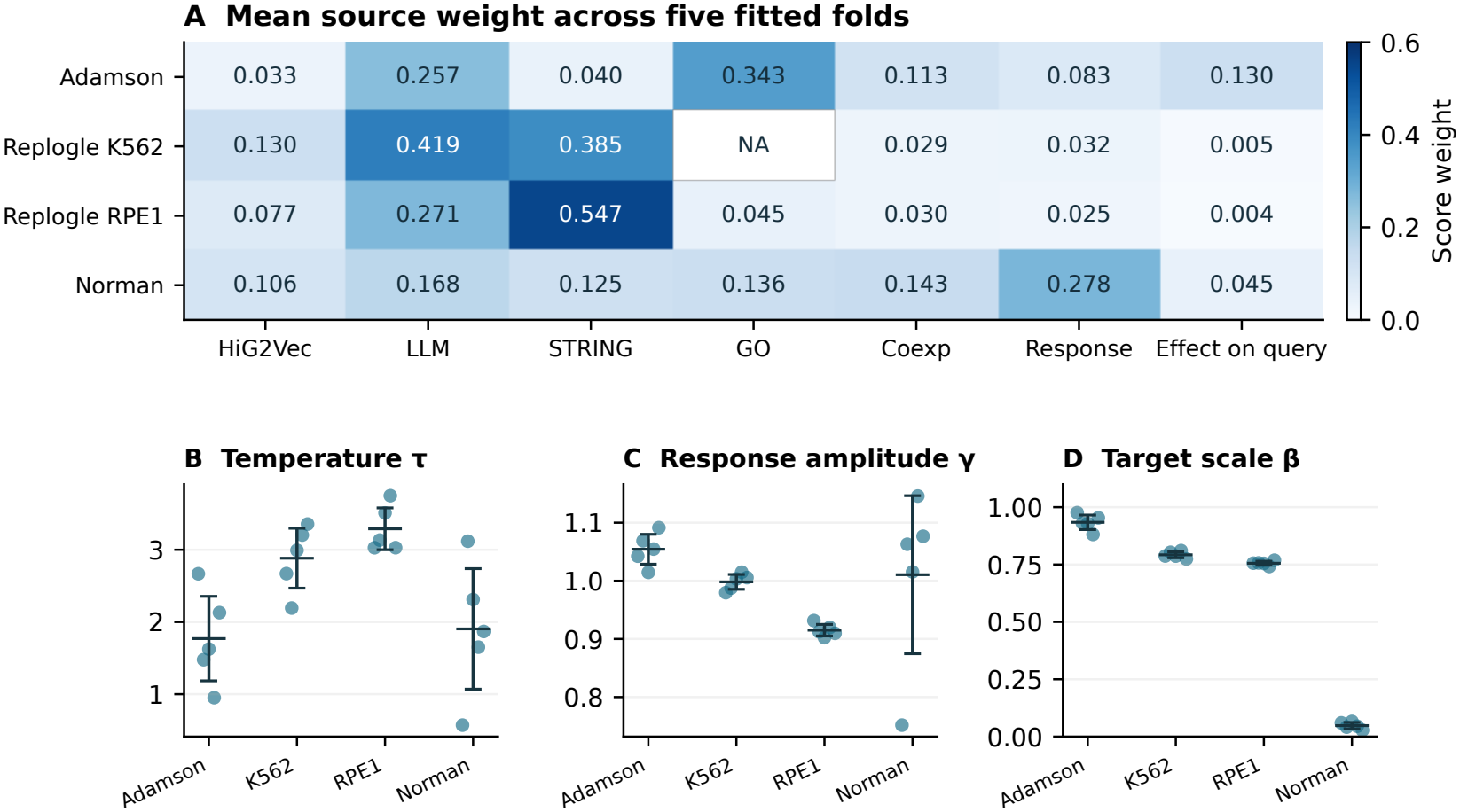
Source-weights across datasets. The heatmap gives mean source weight over five folds. Points show individual-fold temperature, response amplitude and target scale, with fold summaries. This shows as to how our model is interpretable, and from where it may derive information used for perturbed gene expressionprediction.

**Figure S4:**
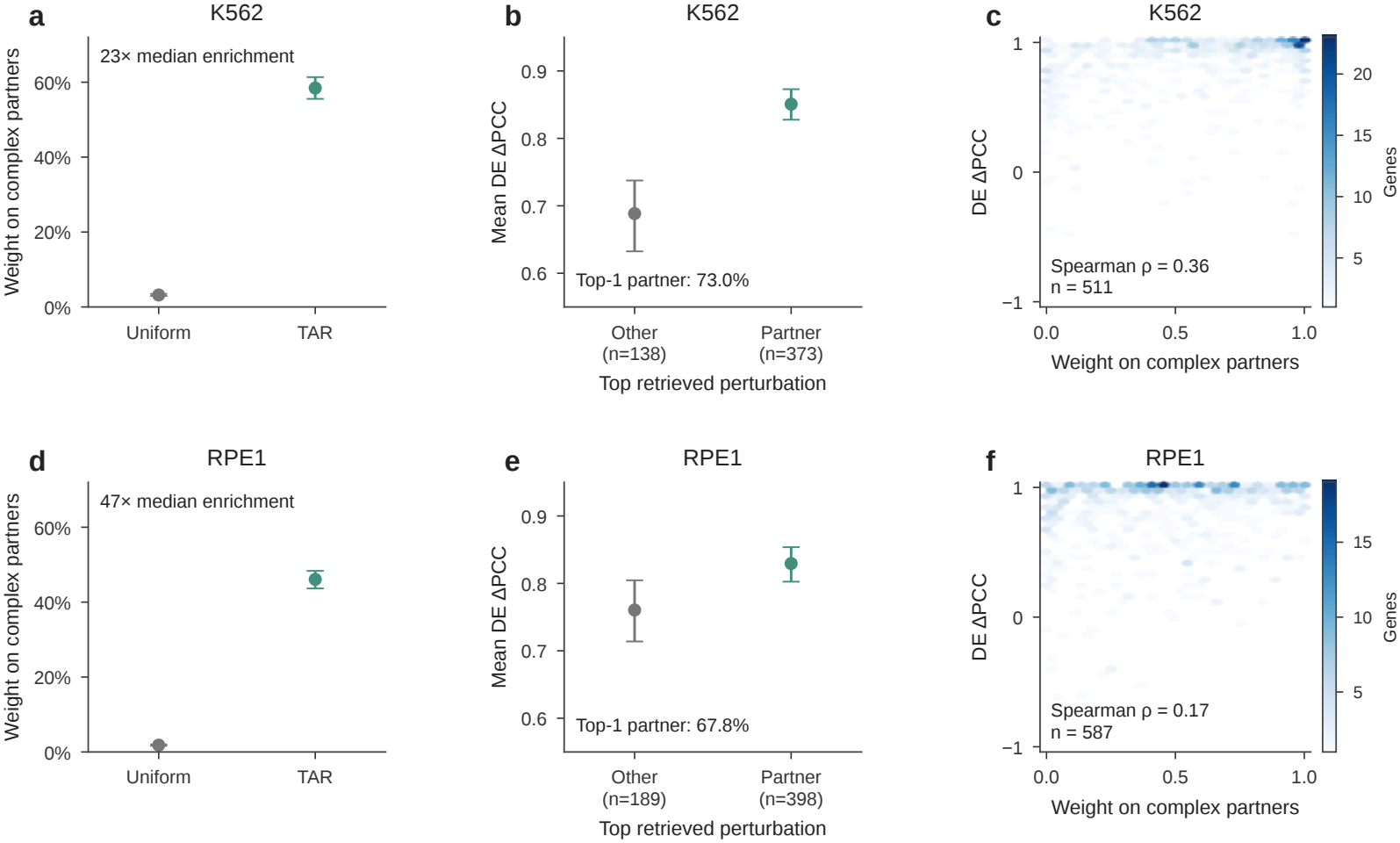
Retrieval of CORUM complex partners in K562 (a–c) and RPE1 (d–f). The analysis includes test genes with at least one bank partner (511 and 587, respectively). Panels show the total weight assigned to partners under uniform and fitted retrieval weights, DE ΔPCC grouped by whether the top-weighted reference is a complex partner, and the association between partner weight and accuracy. Error bars indicate 95% condition-bootstrap confidence intervals.

**Figure S5:**
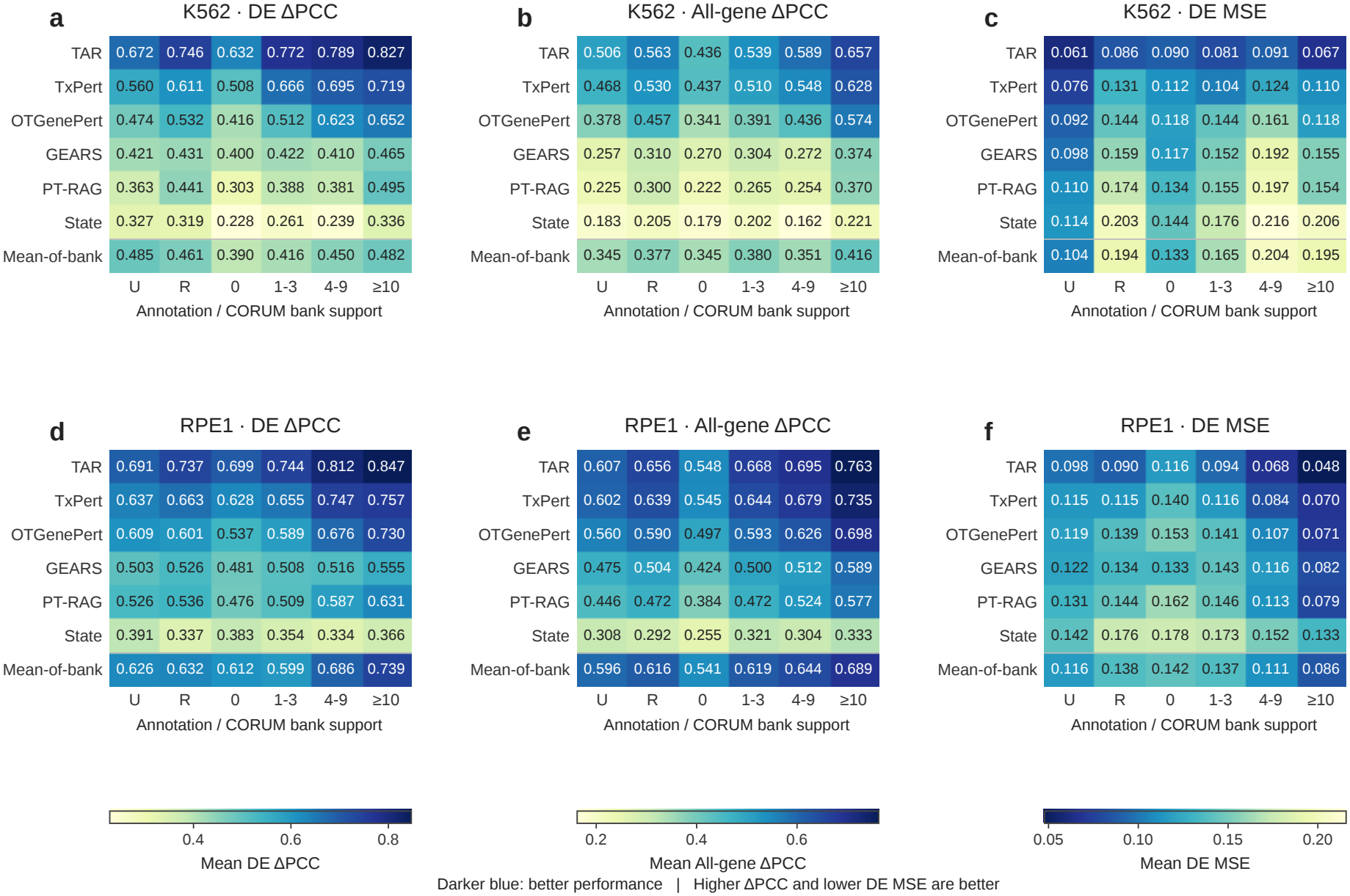
Test performance by reference-bank support in K562 (a–c) and RPE1 (d–f). Cells show mean DE ΔPCC, all-gene ΔPCC or DE MSE on conditions scored by all displayed models. Groups include unannotated genes, Reactome-only genes and genes grouped by the number of CORUM partners in the training bank. Each metric uses a common colour scale across datasets.

**Figure S6:**
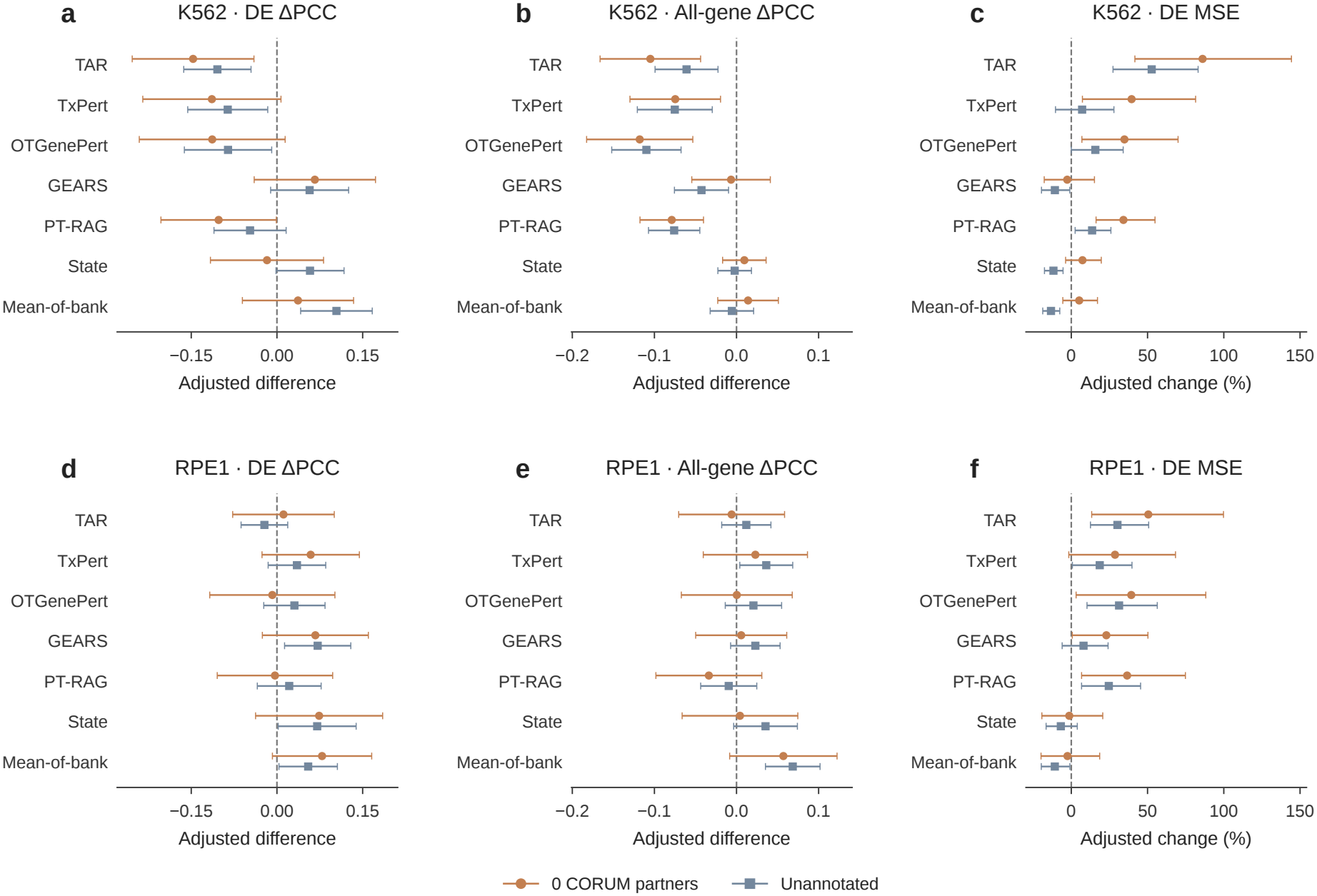
Adjusted performance contrasts for genes with no CORUM partner in the bank and for unannotated genes, relative to genes with at least ten CORUM partners. Panels show DE ΔPCC, all-gene ΔPCC and percentage change in DE MSE for K562 (a–c) and RPE1 (d–f). Contrasts account for DE-gene and transcriptome-wide perturbation effect sizes, target measurement and fold.

**Figure S7:**
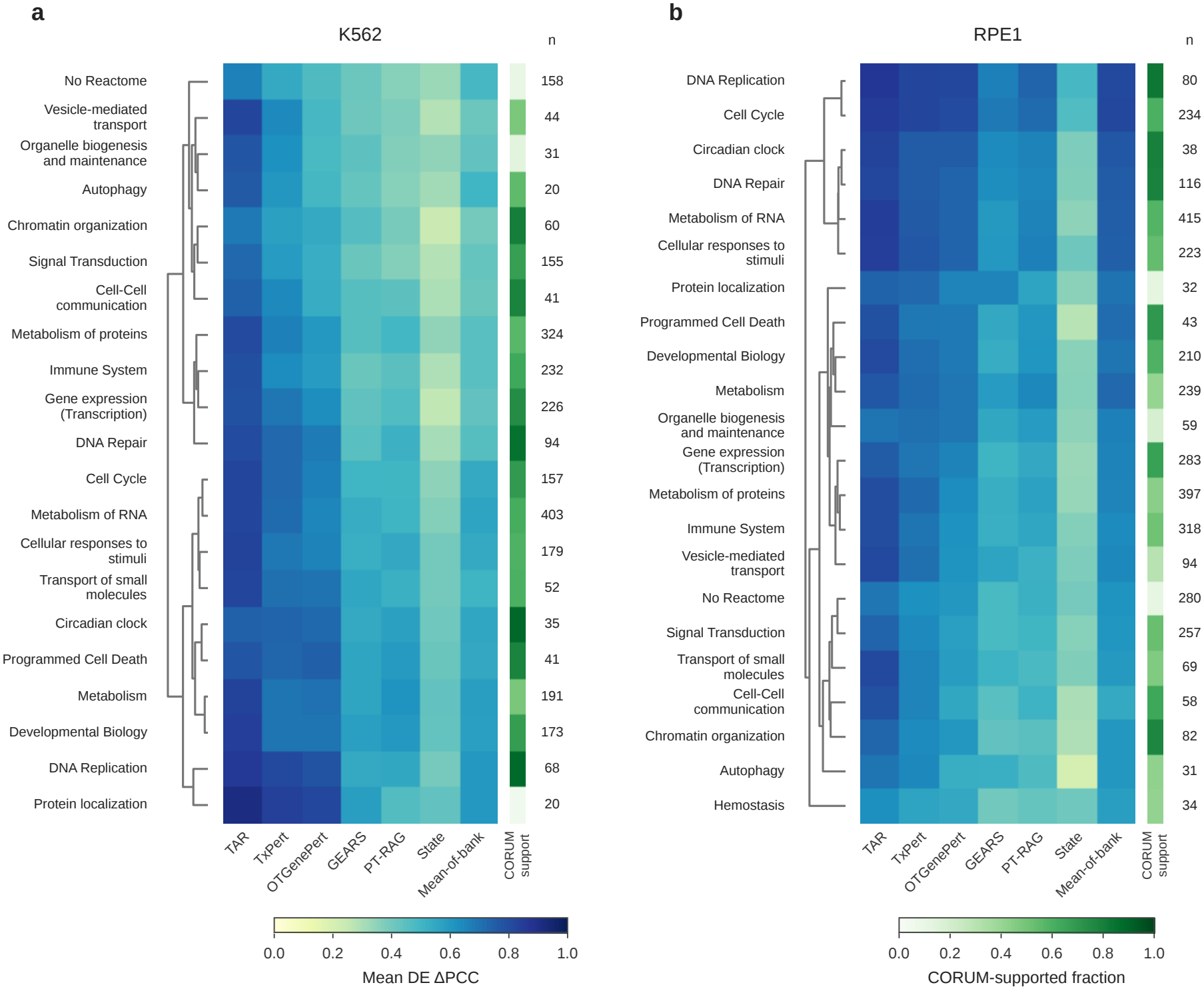
Mean DE ΔPCC by Reactome top-level category in K562 (a) and RPE1 (b). Categories can overlap and are clustered by model-score profiles. Side annotations give the fraction of genes with a CORUM partner in the bank.

**Figure S8:**
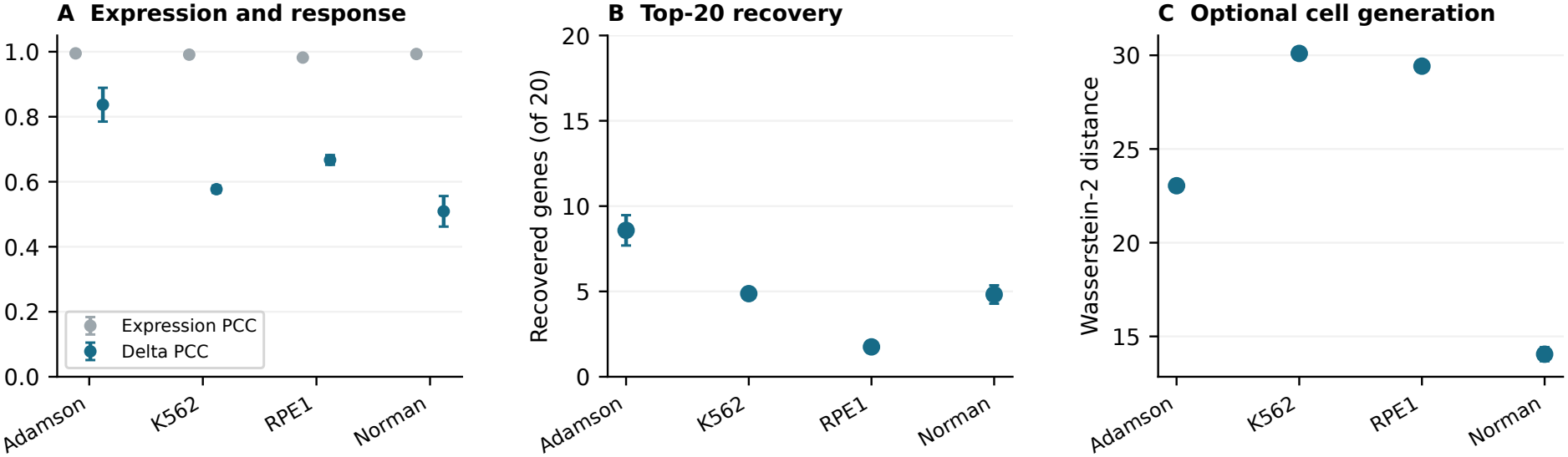
Diagnostic endpoints across datasets. Expression agreement, perturbation-response agreement and top-gene recovery measure different properties of the prediction. The distribution panel concerns optional generated cells and should be read under its own evaluation protocol.

**Figure S9:**
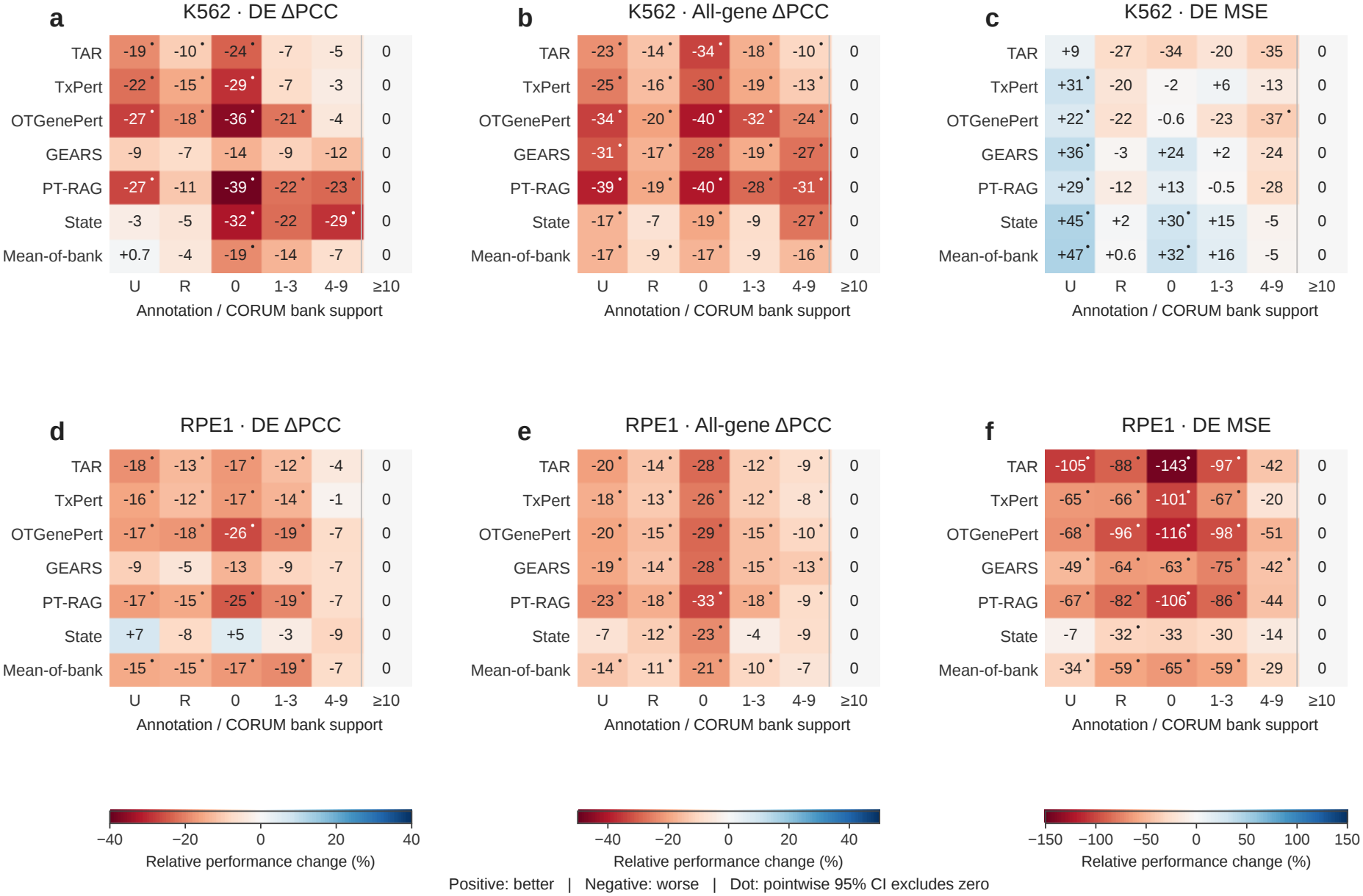
Changes in accuracy relative to each model’s own group with at least ten CORUM partners. Correlation and DE MSE differences are oriented so positive values mean better performance. Markers indicate pointwise paired condition-bootstrap intervals excluding zero. The display measures within-model bank-support sensitivity, not absolute model ranking.

**Figure S10:**
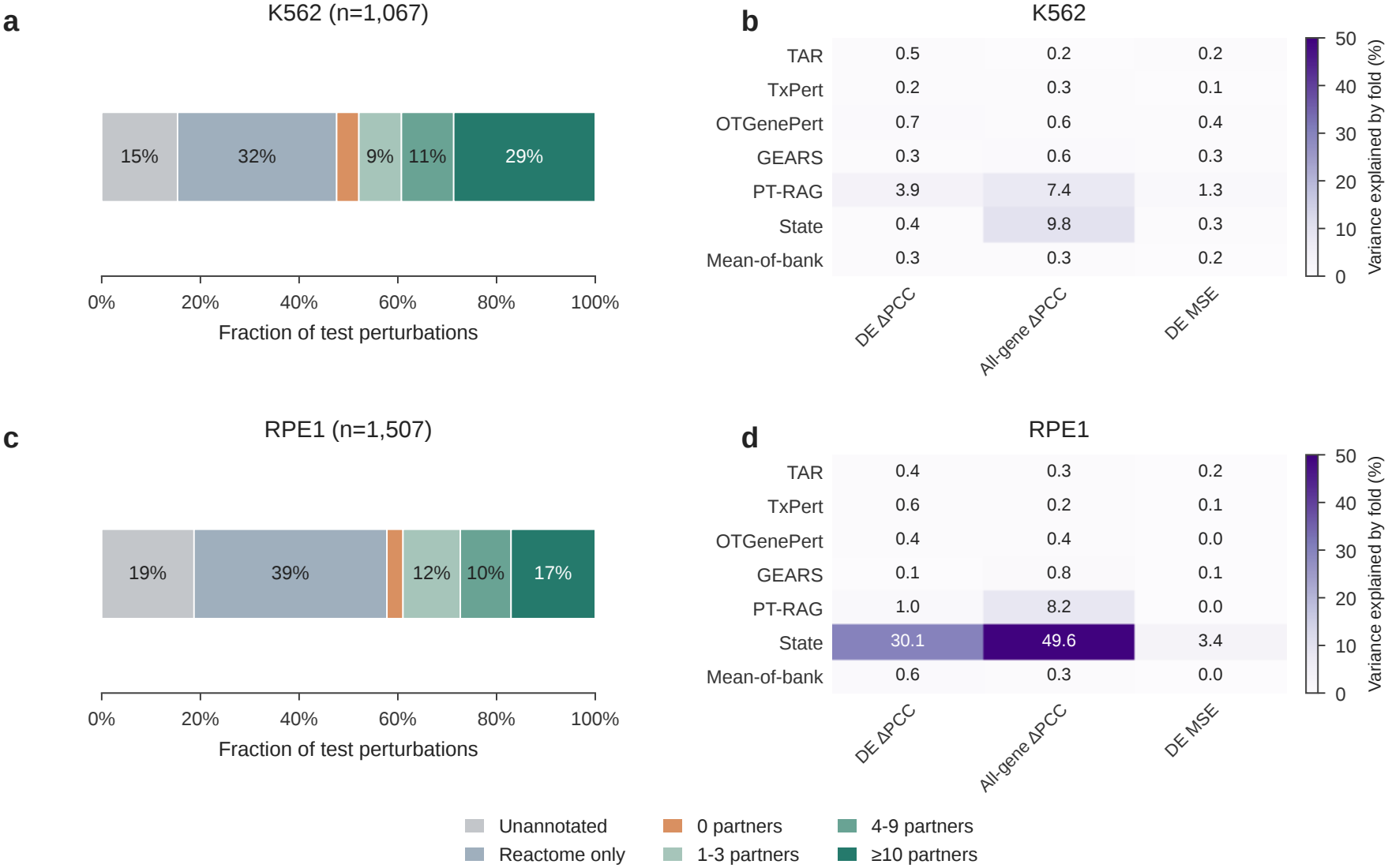
Composition of bank-support groups and variation associated with the held-out fold in K562 and RPE1. Fold variation reflects both changes in test conditions and the fitted model. Adamson is omitted from this grouped analysis because its held-out sets are small.

**Figure S11:**
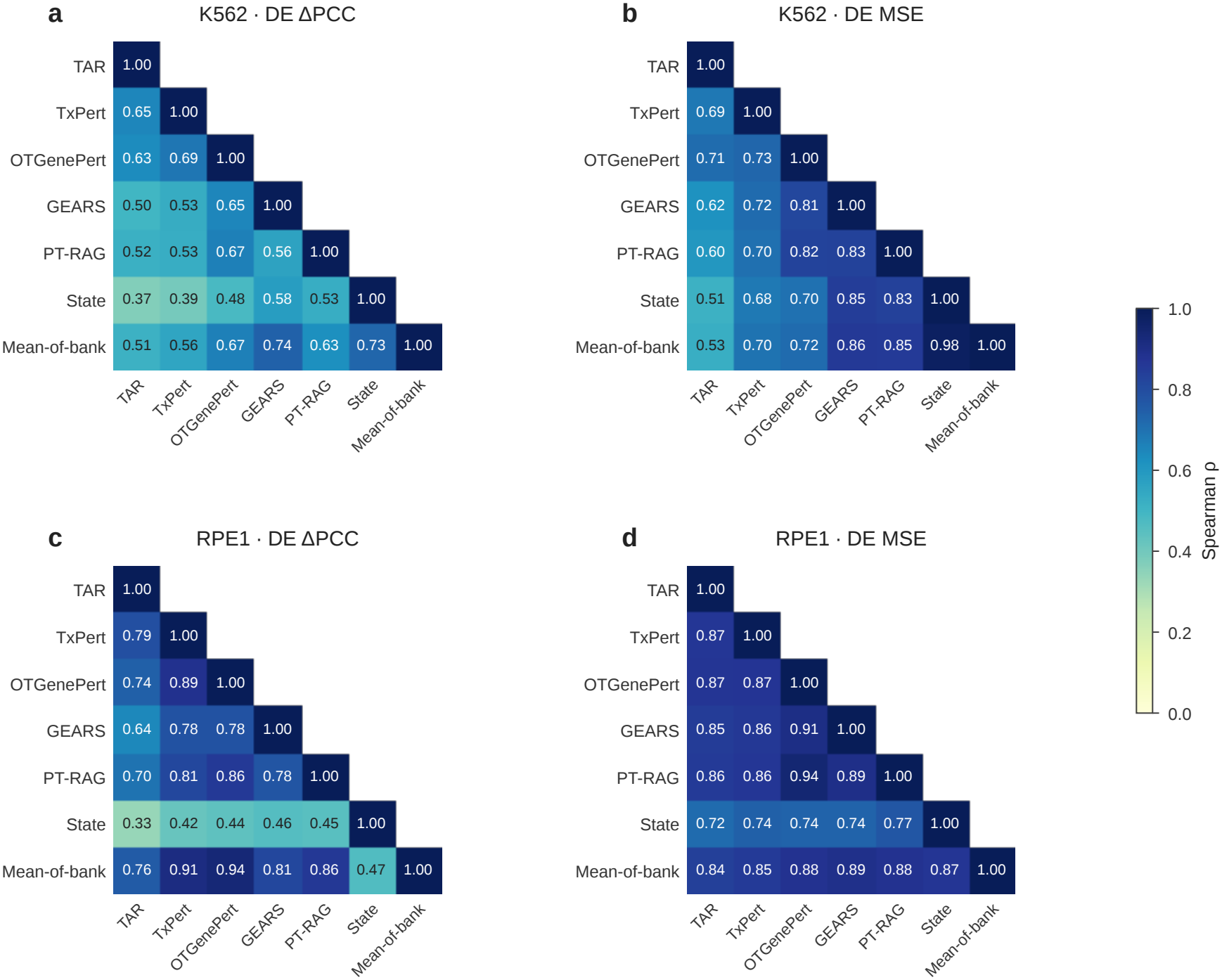
Spearman correlations of per-condition DE ΔPCC and DE MSE across models on shared conditions. Correlations show whether models order conditions similarly by difficulty; they do not imply similar average accuracy.

**Table 6:** Adamson.

| Metric | TAR | TxPert | GEARS | scLAMBDA | State | PT-RAG | OTGenePert |
|---|---|---|---|---|---|---|---|
| Folds | 5 | 5 | 4 | 5 | 5 | 5 | 5 |
| *Prediction and distribution* |  |  |  |  |  |  |  |
| MSE ↓ | 0.0029 ± 0.0012 | 0.0100 ± 0.011 | 0.0053 ± 0.0017 | 0.0043 ± 0.0015 | 0.0057 ± 0.0019 | 0.0041 ± 0.0013 | 0.0040 ± 0.0016 |
| DE MSE ↓ | 0.072 ± 0.050 | 0.310 ± 0.260 | 0.174 ± 0.075 | 0.137 ± 0.051 | 0.185 ± 0.072 | 0.125 ± 0.050 | 0.133 ± 0.056 |
| Average *p*-value | – | 0.985 ± 0.029 | – | 0.993 ± 0.0017 | – | – | 0.996 ± 0.0006 |
| PCC ↑ | 0.995 ± 0.0019 | 0.991 ± 0.0025 | 0.992 ± 0.0027 | 0.993 ± 0.0025 | 0.991 ± 0.0030 | 0.993 ± 0.0020 | 0.994 ± 0.0024 |
| DE PCC ↑ | 0.982 ± 0.010 | 0.958 ± 0.016 | 0.954 ± 0.018 | 0.958 ± 0.016 | 0.949 ± 0.020 | 0.970 ± 0.0091 | 0.967 ± 0.011 |
| ΔPCC ↑ | 0.837 ± 0.052 | 0.661 ± 0.180 | 0.718 ± 0.066 | 0.731 ± 0.049 | 0.616 ± 0.068 | 0.690 ± 0.068 | 0.757 ± 0.101 |
| DE ΔPCC ↑ | 0.921 ± 0.063 | 0.745 ± 0.087 | 0.800 ± 0.102 | 0.847 ± 0.055 | 0.551 ± 0.080 | 0.604 ± 0.102 | 0.808 ± 0.103 |
| Sign-flip fraction ↓ | 0.250 ± 0.020 | 0.339 ± 0.072 | 0.293 ± 0.031 | 0.291 ± 0.015 | 0.334 ± 0.030 | 0.316 ± 0.028 | 0.312 ± 0.036 |
| DE sign-flip fraction ↓ | 0.052 ± 0.033 | 0.139 ± 0.064 | 0.117 ± 0.033 | 0.074 ± 0.024 | 0.107 ± 0.032 | 0.098 ± 0.045 | 0.101 ± 0.055 |
| Wasserstein-2 ↓ | 23.04 ± 0.223 | 23.91 ± 1.17 | 29.07 ± 0.315 | 22.01 ± 0.530 | 30.70 ± 0.462 | 30.52 ± 0.206 | 22.29 ± 0.254 |
| EMD ↓ | 22.78 ± 0.222 | 23.66 ± 1.21 | 28.74 ± 0.319 | 21.71 ± 0.549 | 30.42 ± 0.473 | 30.24 ± 0.205 | 22.03 ± 0.266 |
| Sinkhorn ↓ | – | 1.11 × 10<sup>4</sup> ± 301.1 | 9649.1 ± 85.91 | 4.87 × 10<sup>4</sup> ± 2200.7 | 8523.7 ± 148.5 | 8438.0 ± 75.57 | 9744.3 ± 282.5 |
| Sliced Wasserstein ↓ | – | 0.334 ± 0.011 | 0.087 ± 0.0066 | 0.231 ± 0.0086 | 0.081 ± 0.013 | 0.072 ± 0.0037 | 0.256 ± 0.0063 |
| MMD ↓ | – | 1.000 ± 2.07 × 10<sup>−6</sup> | 0.0057 ± 0.0003 | 0.018 ± 0.0027 | – | – | 0.100 ± 0.015 |
| *DEG recovery* |  |  |  |  |  |  |  |
| DEG overlap ↑ | 8.58 ± 0.889 | 8.29 ± 0.376 | 7.23 ± 0.335 | 7.43 ± 0.417 | 7.11 ± 1.38 | 8.03 ± 0.781 | 8.02 ± 1.93 |
| DEG accuracy ↑ | 0.995 ± 0.0004 | 0.995 ± 0.0001 | 0.995 ± 0.0001 | 0.995 ± 0.0002 | 0.995 ± 0.0005 | 0.995 ± 0.0003 | 0.995 ± 0.0008 |
| DEG precision ↑ | 0.429 ± 0.044 | 0.415 ± 0.019 | 0.362 ± 0.017 | 0.371 ± 0.021 | 0.355 ± 0.069 | 0.401 ± 0.039 | 0.401 ± 0.097 |
| DEG recall ↑ | 0.429 ± 0.044 | 0.415 ± 0.019 | 0.362 ± 0.017 | 0.371 ± 0.021 | 0.355 ± 0.069 | 0.401 ± 0.039 | 0.401 ± 0.097 |
| DEG F1 ↑ | 0.429 ± 0.044 | 0.415 ± 0.019 | 0.362 ± 0.017 | 0.371 ± 0.021 | 0.355 ± 0.069 | 0.401 ± 0.039 | 0.401 ± 0.097 |
| DEG Jaccard ↑ | 0.283 ± 0.034 | 0.267 ± 0.014 | 0.224 ± 0.014 | 0.237 ± 0.017 | 0.223 ± 0.052 | 0.259 ± 0.030 | 0.261 ± 0.072 |

**Table 7:** Replogle K562 Essential.

| Metric | TAR | TxPert | GEARS | scLAMBDA | State | PT-RAG | OTGenePert |
|---|---|---|---|---|---|---|---|
| Folds | 5 | 5 | 5 | 5 | 5 | 5 | 5 |
| *Prediction and distribution* |  |  |  |  |  |  |  |
| MSE ↓ | 0.0048 ± 0.0003 | 0.0053 ± 0.0004 | 0.0086 ± 0.0007 | 0.0057 ± 0.0005 | 0.011 ± 0.0014 | 0.0093 ± 0.0011 | 0.0059 ± 0.0003 |
| DE MSE ↓ | 0.077 ± 0.0055 | 0.114 ± 0.0062 | 0.151 ± 0.0085 | 0.129 ± 0.0086 | 0.187 ± 0.0093 | 0.157 ± 0.021 | 0.129 ± 0.011 |
| Average *p*-value | – | 1.00 ± 0 | – | – | – | – | – |
| PCC ↑ | 0.991 ± 0.0005 | 0.990 ± 0.0008 | 0.985 ± 0.0013 | 0.990 ± 0.0009 | 0.980 ± 0.0027 | 0.983 ± 0.0017 | 0.989 ± 0.0005 |
| DE PCC ↑ | 0.943 ± 0.0026 | 0.931 ± 0.0050 | 0.919 ± 0.0063 | 0.926 ± 0.0031 | 0.911 ± 0.0053 | 0.920 ± 0.0015 | 0.927 ± 0.0043 |
| ΔPCC ↑ | 0.577 ± 0.011 | 0.544 ± 0.012 | 0.316 ± 0.015 | 0.406 ± 0.0075 | 0.131 ± 0.035 | 0.216 ± 0.041 | 0.466 ± 0.020 |
| DE ΔPCC ↑ | 0.759 ± 0.021 | 0.642 ± 0.017 | 0.436 ± 0.019 | 0.576 ± 0.027 | 0.239 ± 0.022 | 0.365 ± 0.059 | 0.560 ± 0.034 |
| Sign-flip fraction ↓ | 0.345 ± 0.0023 | 0.353 ± 0.0041 | 0.426 ± 0.0038 | 0.366 ± 0.0012 | 0.457 ± 0.0099 | 0.430 ± 0.015 | 0.377 ± 0.0082 |
| DE sign-flip fraction ↓ | 0.179 ± 0.013 | 0.206 ± 0.020 | 0.346 ± 0.015 | 0.241 ± 0.012 | 0.372 ± 0.016 | 0.314 ± 0.030 | 0.262 ± 0.013 |
| Wasserstein-2 ↓ | 30.10 ± 0.130 | 29.54 ± 0.145 | 39.12 ± 0.124 | 29.07 ± 0.147 | 40.89 ± 0.325 | 41.35 ± 0.531 | 29.04 ± 0.113 |
| EMD ↓ | 29.81 ± 0.125 | 29.25 ± 0.139 | 38.83 ± 0.122 | 28.76 ± 0.143 | 40.61 ± 0.348 | 41.06 ± 0.515 | 28.75 ± 0.108 |
| Sinkhorn ↓ | – | 1.01 × 10<sup>4</sup> ± 11.29 | 9644.5 ± 14.80 | 1.29 × 10<sup>5</sup> ± 1798.9 | 9755.9 ± 27.44 | 9696.6 ± 16.45 | 9658.3 ± 27.26 |
| Sliced Wasserstein ↓ | – | 0.418 ± 0.0015 | 0.124 ± 0.0042 | 0.320 ± 0.0019 | 0.136 ± 0.0062 | 0.131 ± 0.0049 | 0.343 ± 0.0054 |
| MMD ↓ | – | 1.00 ± 4.36 × 10<sup>−7</sup> | 0.0060 ± 0.0003 | – | – | – | 0.069 ± 0.0031 |
| *DEG recovery* |  |  |  |  |  |  |  |
| DEG overlap ↑ | 4.87 ± 0.195 | 4.25 ± 0.127 | 1.98 ± 0.226 | 3.70 ± 0.131 | 1.03 ± 0.373 | 1.84 ± 0.413 | 3.22 ± 0.135 |
| DEG accuracy ↑ | 0.994 ± 7.80 × 10<sup>−5</sup> | 0.994 ± 5.10 × 10<sup>−5</sup> | 0.993 ± 9.03 × 10<sup>−5</sup> | 0.993 ± 5.24 × 10<sup>−5</sup> | 0.992 ± 0.0001 | 0.993 ± 0.0002 | 0.993 ± 5.42 × 10<sup>−5</sup> |
| DEG precision ↑ | 0.243 ± 0.0098 | 0.212 ± 0.0064 | 0.099 ± 0.011 | 0.185 ± 0.0066 | 0.052 ± 0.019 | 0.092 ± 0.021 | 0.161 ± 0.0068 |
| DEG recall ↑ | 0.243 ± 0.0098 | 0.212 ± 0.0064 | 0.099 ± 0.011 | 0.185 ± 0.0066 | 0.052 ± 0.019 | 0.092 ± 0.021 | 0.161 ± 0.0068 |
| DEG F1 ↑ | 0.243 ± 0.0098 | 0.212 ± 0.0064 | 0.099 ± 0.011 | 0.185 ± 0.0066 | 0.052 ± 0.019 | 0.092 ± 0.021 | 0.161 ± 0.0068 |
| DEG Jaccard ↑ | 0.152 ± 0.0059 | 0.131 ± 0.0045 | 0.057 ± 0.0069 | 0.113 ± 0.0045 | 0.028 ± 0.010 | 0.053 ± 0.013 | 0.097 ± 0.0049 |

**Table 8:** Replogle RPE1 Essential.

| Metric | TAR | TxPert | GEARS | scLAMBDA | State | PT-RAG | OTGenePert |
|---|---|---|---|---|---|---|---|
| Folds | 5 | 5 | 5 | 5 | 5 | 5 | 5 |
| *Prediction and distribution* |  |  |  |  |  |  |  |
| MSE ↓ | 0.0091 ± 0.0003 | 0.010 ± 0.0004 | 0.015 ± 0.0008 | 0.011 ± 0.0007 | 0.023 ± 0.0055 | 0.015 ± 0.0025 | 0.011 ± 0.0003 |
| DE MSE ↓ | 0.083 ± 0.0063 | 0.105 ± 0.0054 | 0.122 ± 0.0063 | 0.119 ± 0.0049 | 0.159 ± 0.047 | 0.128 ± 0.0047 | 0.121 ± 0.0042 |
| Average *p*-value | – | 1.000 ± 7.01 × 10<sup>−6</sup> | – | – | – | – | – |
| PCC ↑ | 0.982 ± 0.0006 | 0.979 ± 0.0008 | 0.969 ± 0.0017 | 0.979 ± 0.0015 | 0.955 ± 0.010 | 0.970 ± 0.0040 | 0.978 ± 0.0007 |
| DE PCC ↑ | 0.748 ± 0.021 | 0.729 ± 0.021 | 0.696 ± 0.024 | 0.733 ± 0.021 | 0.708 ± 0.018 | 0.714 ± 0.025 | 0.721 ± 0.022 |
| ΔPCC ↑ | 0.667 ± 0.015 | 0.651 ± 0.013 | 0.512 ± 0.021 | 0.559 ± 0.016 | 0.216 ± 0.174 | 0.375 ± 0.069 | 0.604 ± 0.017 |
| DE ΔPCC ↑ | 0.791 ± 0.027 | 0.682 ± 0.026 | 0.523 ± 0.011 | 0.665 ± 0.018 | 0.259 ± 0.184 | 0.417 ± 0.057 | 0.630 ± 0.025 |
| Sign-flip fraction ↓ | 0.312 ± 0.0042 | 0.315 ± 0.0038 | 0.376 ± 0.0071 | 0.323 ± 0.0044 | 0.430 ± 0.046 | 0.388 ± 0.022 | 0.342 ± 0.0058 |
| DE sign-flip fraction ↓ | 0.167 ± 0.0088 | 0.184 ± 0.0095 | 0.256 ± 0.0068 | 0.187 ± 0.0094 | 0.316 ± 0.118 | 0.240 ± 0.012 | 0.209 ± 0.0039 |
| Wasserstein-2 ↓ | 29.42 ± 0.076 | 29.02 ± 0.062 | 38.84 ± 0.091 | 28.24 ± 0.110 | 39.81 ± 0.349 | 39.34 ± 0.590 | 28.24 ± 0.083 |
| EMD ↓ | 29.17 ± 0.070 | 28.77 ± 0.057 | 38.59 ± 0.090 | 27.94 ± 0.103 | 39.62 ± 0.343 | 39.14 ± 0.592 | 27.94 ± 0.076 |
| Sinkhorn ↓ | – | 1.03 × 10<sup>4</sup> ± 11.84 | 9602.8 ± 16.09 | 1.17 × 10<sup>5</sup> ± 2423.8 | 9772.5 ± 60.66 | 9626.8 ± 44.28 | 9471.2 ± 21.44 |
| Sliced Wasserstein ↓ | – | 0.408 ± 0.0029 | 0.154 ± 0.0050 | 0.289 ± 0.0019 | 0.178 ± 0.012 | 0.157 ± 0.0091 | 0.321 ± 0.0035 |
| MMD ↓ | – | 1.00 ± 7.59 × 10<sup>−7</sup> | 0.0042 ± 0.0002 | – | – | – | 0.064 ± 0.0040 |
| *DEG recovery* |  |  |  |  |  |  |  |
| DEG overlap ↑ | 1.75 ± 0.161 | 1.33 ± 0.102 | 1.11 ± 0.169 | 1.34 ± 0.047 | 0.911 ± 0.126 | 1.07 ± 0.122 | 1.11 ± 0.074 |
| DEG accuracy ↑ | 0.993 ± 6.44 × 10<sup>−5</sup> | 0.993 ± 4.08 × 10<sup>−5</sup> | 0.992 ± 6.76 × 10<sup>−5</sup> | 0.993 ± 1.88 × 10<sup>−5</sup> | 0.992 ± 5.03 × 10<sup>−5</sup> | 0.992 ± 4.88 × 10<sup>−5</sup> | 0.992 ± 2.94 × 10<sup>−5</sup> |
| DEG precision ↑ | 0.088 ± 0.0080 | 0.066 ± 0.0051 | 0.055 ± 0.0085 | 0.067 ± 0.0023 | 0.046 ± 0.0063 | 0.054 ± 0.0061 | 0.055 ± 0.0037 |
| DEG recall ↑ | 0.088 ± 0.0080 | 0.066 ± 0.0051 | 0.055 ± 0.0085 | 0.067 ± 0.0023 | 0.046 ± 0.0063 | 0.054 ± 0.0061 | 0.055 ± 0.0037 |
| DEG F1 ↑ | 0.088 ± 0.0080 | 0.066 ± 0.0051 | 0.055 ± 0.0085 | 0.067 ± 0.0023 | 0.046 ± 0.0063 | 0.054 ± 0.0061 | 0.055 ± 0.0037 |
| DEG Jaccard ↑ | 0.050 ± 0.0050 | 0.037 ± 0.0034 | 0.030 ± 0.0048 | 0.038 ± 0.0012 | 0.025 ± 0.0036 | 0.029 ± 0.0034 | 0.030 ± 0.0021 |

**Table 9:**
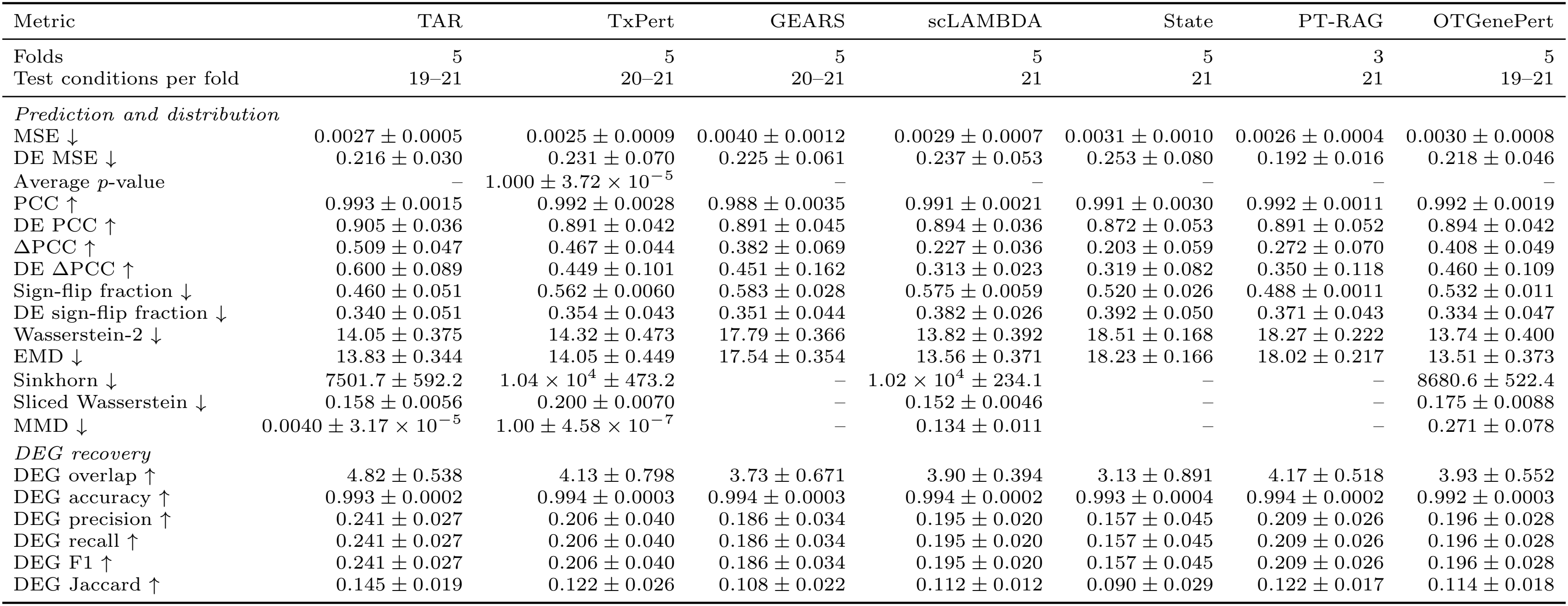
Norman.

## References

[1] Lotfollahi M, Wolf FA, Theis FJ. scGen predicts single-cell perturbation responses. Nature Methods. 2019;16:715–721. 10.1038/s41592-019-0494-8.

[2] Roohani Y, Huang K, Leskovec J. Predicting transcriptional outcomes of novel multigene perturbations with GEARS. Nature Biotechnology. 2024;42:927–935. 10.1038/s41587-023-01905-6.

[3] Wang G, Liu T, Zhao J, et al. Modeling and predicting single-cell multi-gene perturbation responses with scLAMBDA. bioRxiv. 2024. 10.1101/2024.12.04.626878.

[4] Wenkel F, Tu W, Masschelein C, et al. TxPert: using multiple knowledge graphs for prediction of transcriptomic perturbation effects. Nature Biotechnology. 2026. 10.1038/s41587-026-03113-4.

[5] Adduri AK, Gautam D, Bevilacqua B, et al. Predicting cellular responses to perturbation across diverse contexts with State. Cell. 2026;189:5914–5931.e20. 10.1016/j.cell.2026.07.052.

[6] Do C, Lähdesmäki H. Predicting single-cell responses to novel genetic perturbations with optimal transport. bioRxiv. 2026. 10.64898/2026.01.08.698172.

[7] Bunne C, Stark SG, Gut G, et al. Learning single-cell perturbation responses using neural optimal transport. Nature Methods. 2023;20:1759–1768. 10.1038/s41592-023-01969-x.

[8] Ahlmann-Eltze C, Huber W, Anders S. Deep-learning-based gene perturbation effect prediction does not yet outperform simple linear baselines. Nature Methods. 2025;22:1657–1661. 10.1038/s41592-025-02772-6.

[9] Wong DR, Hill AS, Moccia R. Simple controls exceed best deep learning algorithms and reveal foundation model effectiveness for predicting genetic perturbations. Bioinformatics. 2025;41(6):btaf317. 10.1093/bioinformatics/btaf317.

[10] Di Francesco AG, Rubbi A, Jain R, Liò P. Differentiable Retrieval-Augmented Generation for Predicting Cellular Responses to Gene Perturbation. arXiv. 2026. https://arxiv.org/abs/2603.07233.

[11] Kim J, Kim D, Sohn KA. HiG2Vec: hierarchical representations of Gene Ontology and genes in the Poincaréball. Bioinformatics. 2021;37(18):2971–2980. 10.1093/bioinformatics/btab193.

[12] Chen Y, Zou J. Simple and effective embedding model for single-cell biology built from ChatGPT. Nature Biomedical Engineering. 2025;9(4):483–493. 10.1038/s41551-024-01284-6.

[13] Szklarczyk D, Nastou K, Koutrouli M, et al. The STRING database in 2025: protein networks with directionality of regulation. Nucleic Acids Research. 2025;53:D730–D737. 10.1093/nar/gkae1113.

[14] The Gene Ontology Consortium. The Gene Ontology knowledgebase in 2026. Nucleic Acids Research. 2026;54:D1779–D1792. 10.1093/nar/gkaf1292.

[15] Adamson B, Norman TM, Jost M, et al. A multiplexed single-cell CRISPR screening platform enables systematic dissection of the unfolded protein response. Cell. 2016;167(7):1867–1882.e21. 10.1016/j.cell.2016.11.048.

[16] Replogle JM, Saunders RA, Pogson AN, et al. Mapping information-rich genotype–phenotype landscapes with genome-scale Perturb-seq. Cell. 2022;185(14):2559–2575.e28. 10.1016/j.cell.2022.05.013.

[17] Norman TM, Horlbeck MA, Replogle JM, et al. Exploring genetic interaction manifolds constructed from rich single-cell phenotypes. Science. 2019;365(6455):786–793. 10.1126/science.aax4438.

[18] Giurgiu M, Reinhard J, Brauner B, et al. CORUM: the comprehensive resource of mammalian protein complexes—2019. Nucleic Acids Research. 2019;47:D559–D563. 10.1093/nar/gky973.

[19] Milacic M, Beavers D, Conley P, et al. The Reactome Pathway Knowledgebase 2024. Nucleic Acids Research. 2024;52:D672–D678. 10.1093/nar/gkad1025.

